# SpeedyCell: whole-cell simulation of JCVI-syn3A in a minute

**DOI:** 10.64898/2026.12.19.775532

**Authors:** Tom Kimpson, Mark B. Flegg, Jennifer A. Flegg

## Abstract

Whole-cell models simulate every known process in a cell, but are typically slow, taking hours or days of compute for a single cell cycle. Rare-event statistics and probabilistic predictions need large ensembles of cells to be simulated, while uncertainty quantification, simulation-based inference and training machine-learning models require many runs across parameter values. Slow simulation limits all of these. Here we present SpeedyCell, a Julia reimplementation of the published well-stirred hybrid chemical master equation–ordinary differential equation whole-cell model of the minimal bacterium JCVI-syn3A. It simulates a full cell cycle in a median of 63 s on one CPU core, with ensemble statistics indistinguishable from the original model’s, according to our tests. SpeedyCell is at least 174 × faster than the reference code (174–231 ×, depending on how the speed-up is defined). One 64-core node simulates 27,473 cells of 20 simulated minutes per hour. We simulate 10,000 full 120-minute cell cycles in 165 core-hours, resolving rare events such as transient metabolite-pool exhaustions down to probabilities of 3 × 10^−4^ per cell. The speed-up also makes uncertainty quantification practical. On synthetic data, we infer two parameters by approximate Bayesian computation and carry the uncertainty through the model into probabilistic predictions. One posterior costs 665–701 core-hours of cell compute, under a day on one 64-core node. With the reference code it would cost an estimated 1.6 × 10^5^ core-hours, about 102 days on that node, or 18 years on one core.

## 1 Introduction

Whole-cell models couple gene expression, metabolism and other cellular processes in one simulation of a growing cell [1, 2]. High computational cost remains a major open challenge for whole-cell modelling [3]. One cell cycle takes about 10 h of compute in the *Mycoplasma genitalium* model [4, 5] and about 4 h in the well-stirred model of the minimal bacterium JCVI-syn3A [6]. The spatial 4D model of syn3A takes 4 to 6 days on two GPUs, and 50 cells needed about 15,000 GPU-hours [7]. Despite modelling a more complex organism, the *Escherichia coli* whole-cell model is faster, at about 15 min per cell, through dedicated software engineering and computationally cheaper submodels [2, 5].

Computational speed matters because each simulated cell is one realisation of a stochastic process. Rare-event statistics, probabilistic predictions and questions about cell-to-cell variability need large ensembles of cells. Similarly, parameter estimation, uncertainty quantification and simulation-based inference need many forward runs across parameter values [8, 9], as in recent attempts at inference with whole-cell models [10]. At hours of compute per cell, these applications are impractically expensive.

This paper presents SpeedyCell [11], a fast Julia reimplementation of the well-stirred JCVI-syn3A model [6] that simulates a full cell cycle in about a minute of compute. JCVI-syn3A is a synthetic bacterium with a near-minimal genome [12, 13], and its metabolism and gene expression are well characterised [13, 14]. We generate SpeedyCell directly from the reference code and test that its ensemble statistics match the reference’s. We make five contributions:

1. **A tested reimplementation**. We export the model from the reference code and generate a Julia simulation from the export. Its ensemble statistics match the reference’s over the full cell cycle, within the stated statistical power of the tests (Section 3.1).
2. **Single-cell acceleration**. On a single core, SpeedyCell is 214 × faster per simulated minute than the reference with two CPUs, and between 174× and 231× faster across definitions, with the gain attributed to specific implementation bottlenecks (Section 3.2).
3. **Multi-core node scaling**. Extending single-cell speed to a full 64-core node exposes a multi-threaded garbage-collection bottleneck; running one single-threaded process per core removes it and achieves 27,473 cells of 20 simulated minutes per node-hour (Section 3.3).
4. **A** 10^4^**-cell ensemble**. We simulate 10,000 full cycles in 165 core-hours of cell compute. We measure how often cells collapse (their metabolism stops, usually because phosphoenolpyruvate runs out) and how much of the variability comes from the initial state. We also measure events too rare for small ensembles to capture, such as ATP or GTP running out in a cell that does not collapse (Section 3.4).
5. **An uncertainty workflow**. On synthetic data, we run a prior predictive ensemble, derive a posterior probability distribution on two parameters by approximate Bayesian computation, and generate a posterior predictive ensemble (Section 3.5).

We refer to the original authors’ code as “the reference” and to our Julia reimplementation as SpeedyCell. Both solve the same mathematical model with identical equations, parameters and coupling rules. They differ only in their numerical and algorithmic machinery: SpeedyCell uses a different stiff differential-equation solver, an accelerated but still exact reaction-selection search for Gillespie’s stochastic simulation algorithm (rather than an approximation), and a counter-based random-number generator.

## 2 Methods

### 2.1 The reference model

We use the authors’ code at git commit db048ac (release v1.0 of Minimal_Cell) [15]. The well-stirred model consists of three coupled components (Fig. 1):

- **Gene expression (chemical master equation, CME)**. Transcription, translation, mRNA degradation and DNA replication are modelled stochastically as a discrete-state reaction network comprising 2,661 molecular species and 2,365 reaction channels. The reference implementation simulates this network in Lattice Microbes [16] using Gillespie’s exact direct method [17].
- **Metabolism (ordinary differential equations, ODEs)**. Central metabolism, lipid synthesis and membrane transport are represented deterministically by a stiff system of coupled ODEs covering 146 metabolite species and 175 reactions, constructed with the authors’ Python package odecell [15]. The system is integrated with SciPy’s lsoda solver [18, 19]—an adaptive integrator that switches automatically between nonstiff Adams and stiff backward differentiation formula methods—through an interpreted Python right-hand side at SciPy’s default tolerances (relative 10^−6^, absolute 10^−12^ mM). Because no analytical Jacobian is supplied, lsoda approximates the Jacobian numerically by finite differences.
- **Coupling**. The stochastic and deterministic submodels communicate through a “hook” executed once per simulated second. At each hook, the reference code converts discrete CME species counts into molar concentrations, reconstructs the ODE system, integrates it over approximately 1 s of simulated time, and rounds the updated concentrations back to integer counts for the CME. Nucleotide consumption by genetic information processes—such as ATP and GTP hydrolysis during translation and nucleoside triphosphate (NTP) incorporation during transcription—is accumulated within the CME and subtracted from the corresponding metabolite pools at the hook (while nucleotides released by mRNA degradation are added back). Once per simulated minute, the reference rebuilds the entire CME reaction network and recomputes 1,434 propensity rate constants from the current nucleotide and amino-acid pools via intermediate disk files.

**Figure 1:**
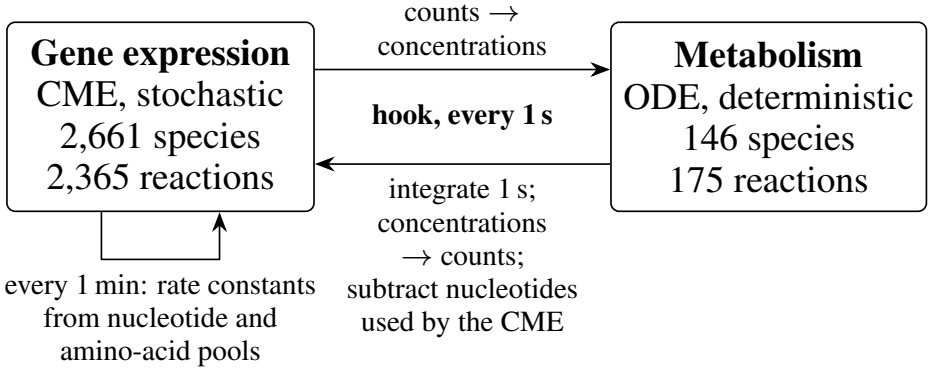
The well-stirred syn3A model. Every simulated second a hook passes the counts of the shared species to the ODE, integrates it for about 1 s, and rounds the result to integer counts for the CME. The hook also subtracts from the metabolite pools the nucleotides that the CME’s reactions have used since the previous hook, such as the ATP and GTP that translation hydrolyses. Every simulated minute the CME’s rate constants are recomputed from the current nucleotide and amino-acid pools.

A cell’s initial mRNA counts are Poisson draws, seeded by an integer process identifier (“procid”). All other initial counts are the same in every cell. The reference does not seed the CME’s random-number generator. Consequently, a procid fixes a cell’s initial state but not its trajectory, and two runs of one procid differ. For this reason, every comparison in this paper is between ensembles, not between trajectories.

We run the reference with small changes to its scripts (Appendix A). None of them is intended to change the numerical results. Each reference cell runs as one job with two CPUs: one for the simulation, one for the output thread of Lattice Microbes.

### 2.2 The SpeedyCell implementation

To eliminate the implementation bottlenecks of the reference code without altering the underlying mathematical model, SpeedyCell separates model specification from simulation and executes the entire coupled workflow in compiled Julia [20]. Below we describe how the model equations and kinetic constants are automatically extracted from the reference code, the numerical solvers used for metabolism and gene expression, the in-memory coupling scheme, the deterministic verification checks and the resulting software package.

#### Export, then generate

In the reference code, several inputs to the ODE and CME solvers are not fixed numbers: every simulated second, Python model builders compute enzyme concentrations and ODE initial concentrations from the current discrete CME molecule counts, and every simulated minute they recompute 1,434 CME reaction rate constants from the current nucleotide and amino-acid counts. Rather than transcribing these thousands of rate laws and builder formulas from Python to Julia by hand, we run the reference’s own model builders once while passing symbolic “traced” objects in place of ordinary numbers for the CME species counts. Through operator overloading, each traced object carries both its numerical value and a symbolic expression recording every arithmetic operation applied to it in terms of the underlying CME species counts. The export therefore captures every quantity that depends on species counts—enzyme concentrations, ODE initial concentrations and per-minute CME rate constants— as an explicit algebraic formula of the CME counts, including conditional clamps and branches in the builders (Appendix B). SpeedyCell [11] translates these exported formulas into native Julia functions, compiles them once, and evaluates them directly in memory at run time without invoking Python. Only the high-level coupling loop (the sequence of operations executed at each hook and minute boundary) is hand-written in Julia, because it is imperative control flow in the reference rather than algebraic model equations.

#### ODE

We integrate the metabolism with FBDF from OrdinaryDiffEq [21], a fixed-leading-coefficient backward differentiation formula (BDF) method of adaptive order for stiff systems, with relative tolerance 10^−8^ and absolute tolerance 10^−12^ mM. The relative tolerance is tighter than the reference’s. The linear solves use KLU [22], a direct sparse lower–upper (LU) factorisation solver. The Jacobian is *J* = *S ∂v/∂c*, where *S* is the stoichiometry matrix, *v* the vector of reaction rates and *c* the vector of metabolite concentrations. We compute *∂v/∂c* by sparse forward-mode automatic differentiation [23–25].

#### CME

We simulate gene expression with an exact stochastic simulation algorithm, in double precision, although reduced precision can speed up this algorithm in smaller models [26]. The algorithm is Gillespie’s direct method [17] paired with the two-level (blocked) reaction search of Mauch and Stalzer [27]. The direct method selects each reaction by summing propensities one reaction at a time until the running total passes a random threshold, an *O*(*M*) linear scan over *M* = 2,365 reactions. We instead partition the reactions into blocks of size 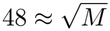 and store the total propensity of each block. Reaction selection then takes two 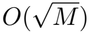 steps: summing block totals to locate the block containing the threshold, and summing individual propensities inside that block. Each step reads at most about 100 values, against up to 2,365 for a linear scan. Because each firing event changes only a small subset of propensities, we update only the totals of the affected blocks. Each reaction retains the exact same selection probability as in Gillespie’s direct method, so the algorithm is mathematically exact rather than approximate. (For even larger reaction networks, other exact acceleration schemes exist, such as constant-complexity optimal event-time binning [28].) Random numbers come from Philox [29], a counter-based generator in which each variate is a deterministic function of a key and a counter. Keying Philox by the seed and the procid gives each cell its own reproducible random stream, independent of which core executes it.

#### Coupling

SpeedyCell follows the reference’s coupling rules in the reference’s order of operations. This includes three behaviours that come from the reference’s implementation, not from the biology (Appendix A): the hook runs at the first CME event after each whole simulated second, not exactly on it; the ODE then integrates a span rounded up to a multiple of 0.1 s; and the reference discards its first simulated minute. SpeedyCell keeps all state in memory. Unlike the reference, it does not rebuild the CME each minute or write intermediate files.

#### Unit checks

Three deterministic checks compare SpeedyCell with the reference at states recorded from reference runs (5 cells, in their first 5 simulated minutes): (i) the ODE right-hand side agrees to 10^−12^ relative at 20 hooks (4 per cell, at random times); (ii) with lsoda run at relative tolerance 10^−8^, the 1 s ODE step agrees with it to a relative error of at most 6.1 × 10^−8^, on every species above 1 nM at the same 20 hooks; and (iii) the rate constants agree to 10^−12^ relative at 20 recorded minute boundaries.

#### Runtime parameters

The export also traces each kinetic constant, as a named value that takes a multiplier at run time, with 1 as the default. It names 805 ODE constants, the catalytic rates, Michaelis constants and transport constants of each reaction. It also names 33 CME constants: the rate constants, dissociation constants and caps of transcription, translation, mRNA degradation and DNA replication. Physical constants, enzyme levels, the growth medium and structural numbers, such as the exponents of rate laws, stay fixed. We check the traced constants two ways. (i) With every multiplier at 1, SpeedyCell reproduces byte for byte the output of 100 cells of 20 simulated minutes run with the constants written in as numbers. (ii) For each constant at multipliers 0.5 and 2, at fixed states, every rate agrees with the reference’s own model builders, rerun with that one constant changed, to a relative error of at most 2 × 10^−14^ over 4,920 comparisons, and every constant changes some rate. Tracing the constants makes SpeedyCell 0.3% slower than writing them in as numbers.

#### Software

SpeedyCell is implemented as the Julia package `SpeedyCell.jl` [11], with four modules: the stochastic simulation algorithm, the CME, the ODE and the coupled cell. It includes the exported model, so it runs without the reference code. One call, `run_cell(model, procid; seed, minutes, params, stop)`, simulates one cell and returns its counts at each simulated minute; `params` sets the multipliers on the kinetic constants and `stop` ends the run early. Scripts run ensembles over many procids and seeds, one process per core. Each cell of 20 recorded minutes allocates 0.63 GB, most of it reclaimed as it runs.

### 2.3 The ensemble tests

The unit checks test the deterministic calculations on fixed inputs. Due to the CME component, a whole-cell model is stochastic, so we test the outputs statistically, by comparing ensembles simulated with SpeedyCell and with the reference. Each ensemble has one cell per procid, and the two ensembles use the same procids. Cells with the same procid share their initial mRNA counts, so the two ensembles are positively correlated cell by cell. We still use unpaired tests, which compare the marginal distributions directly; the correlation makes them conservative. An observable is the count of any one of the 2,661 CME species, or one of seven class totals (mRNA, protein, ATP, the four NTPs, the four deoxynucleoside triphosphates (dNTPs), free amino acids and charged tRNAs), at a given simulated minute. We keep the observables with nonzero variance in either ensemble. We apply three tests.

1. **Observables**. For each observable we run a two-sample Kolmogorov–Smirnov (KS) test, which compares the whole distributions, and a Welch *t*-test, which compares the means.
2. **Event times**. We test when cells reach six milestone events within a single simulated cell cycle, such as the start of DNA replication and surface-area doubling (Table 1). We define these events from the authors’ code. For each event, the KS and Welch tests compare the times of the cells that reach it. Fisher’s exact test compares the fraction of cells that reach it by the last simulated minute, unless every cell in both ensembles reaches it.
3. **Pool check**. This targets the pools that the coupling acts on most directly: ATP, CTP, GTP, UTP, and the NTP and dNTP totals. For each, at every tested simulated minute, the difference between the two means must lie within 3 standard errors of that difference (Appendix C). With only six observables, this check catches smaller shifts in these pools than the full set of tests does.

**Table 1:** Cell-cycle events, used to compare timing in the event-time test (Section 2.3) and in the 10^4^-cell ensemble (Section 3.4). Each is the first recorded minute at which the quantity crosses the threshold.

| Event | Quantity | Threshold |
|---|---|---|
| Replication starts | total gene copies | above one genome (493) |
| Volume cap | cell volume | the reference’s growth cap (twice the initial volume) |
| Chromosome copied | total gene copies | two genomes |
| Second initiation | total gene copies | above two genomes |
| Cycle end | surface area | twice its initial value |
| Collapse | hooks per minute | fewer than 59 |

With thousands of tests in (1) and (2), some would reject by chance alone, so we apply Holm’s correction [30]. It keeps the chance of any false rejection below 5%. Tests (1) and (2) pass if no Holm-adjusted *p*-value is below 0.05. They compare the marginal distribution of each observable. They do not test correlations between observables.

Passing these tests is informative only if they could have failed. We therefore report the *detectable shift*, i.e. how far SpeedyCell’s mean for one observable must be from the reference’s, in pooled standard deviations, for its Welch test to reject half the time after Holm’s correction (Appendix C). Smaller differences can pass unseen.

The cell cycle ends when the surface area has doubled. A cell *collapses* when its metabolism stops, in most cases because it runs out of phosphoenolpyruvate (PEP). Its CME then has simulated seconds with no reaction event, and consequently no hook. Because a hook fires at the first CME event at or after each whole simulated second, a healthy simulated minute contains 59 or 60 hooks depending on boundary timing; we therefore record collapse operationally as the first simulated minute with fewer than 59 hooks. A cell that does not collapse by the last simulated minute is *non-collapsed*.

### 2.4 Timing

We time single cells on one core of an AMD EPYC 7543 processor. For SpeedyCell, we run 5 procids 5 times each and take the median over procids of the mean wall time per simulated minute. For the reference, we run 5 cells with one CPU each, with timers around its main library calls. Timings on these shared nodes drift by about 10% between sessions. For node throughput, we fill one 64-core node with SpeedyCell simulations, in one job for each configuration.

### 2.5 The inference demonstration

We use SpeedyCell to demonstrate an uncertainty quantification workflow on the published model. The workflow has three steps: (i) a prior predictive ensemble carries the prior uncertainty in two parameters through the model to quantities that we want to predict; (ii) approximate Bayesian computation (ABC) then infers the posterior of the two parameters from observations; and (iii) a posterior predictive ensemble carries the remaining uncertainty through the model again, which shows how much the observation narrows the predictions. The observations are synthetic, simulated by SpeedyCell itself at known parameter values, and the prior is hypothetical, chosen for illustration.

#### The parameters

We vary two parameters and keep every other constant at its published value (of the 805 ODE and 33 CME constants that SpeedyCell exposes, Section 2.2). The first, *u*_0_, multiplies the five lipid-uptake constants (of fatty acids, cholesterol, sphingomyelin, phosphatidylcholine and triacylglycerol) by 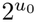. The second, *u*_1_, multiplies the ribosome’s rate constant, which sets the speed of translation, by 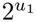. The joint prior is uniform on [−1, 1]^2^, so each multiplier lies within a factor of 2 of its published value. The choice of this pair is not special. We started from four sets of constants, chosen by hand because each controls a process that should change the summary statistics below: lipid uptake, nucleoside transport, DNA replication and translation. A pilot of 5,632 cells kept the two sets that the statistics constrain best: those for which a linearised estimate of the posterior standard deviation, from how the statistics respond to each set alone, is smallest relative to the prior’s (Appendix D). Any pair that the statistics constrain would serve the demonstration equally well.

#### Approximate Bayesian computation

We infer the two parameters with sequential Monte Carlo approximate Bayesian computation (SMC-ABC) [31, 32]. ABC needs no likelihood. Instead, it simulates the model at proposed parameter values and accepts a value when its simulation lies within a tolerance of the observation. SMC-ABC repeats this over a sequence of generations, with a smaller tolerance in each. Here one simulation is an ensemble of *K* = 16 cells at one parameter value, each with its own procid and seed, run to minute 120. We summarise it by two statistics: the logarithm of the surface-area doubling time, and the logarithm of the ratio of gene copies near the origin of replication to those near the terminus, averaged over the cell-cycle age distribution. ABC compares simulations through a scaled Euclidean distance between their statistics. Two simulations at the same parameter values lie a median distance of 1.61 apart; we call this the noise floor. Appendix D defines the statistics and the distance, and gives the SMC settings. Each run uses 250 particles. A run stops when a generation accepts fewer than 5% of its proposals, or once it has run 3,000 simulations in total, over all its generations; its posterior is then its last complete generation.

#### Observations and runs

Because the observations are synthetic, we know the truth that each posterior should recover. We use two observations, A and B, with true values (*u*_0_, *u*_1_) = (−0.39, −0.17) and (0.53, −0.13) respectively. We drew both truths at random from the prior and simulated one 16-cell ensemble at each, with seeds that no other run uses. We run SMC-ABC once on each, and a second time on A with new seeds to check run-to-run variation (Appendix D).

#### Predictive ensembles

Each predictive ensemble has 250 samples of (*u*_0_, *u*_1_). The prior predictive draws them from the prior; the posterior predictive resamples them by weight from the final ABC particles. Each sample is a 16-cell ensemble, 4 procids with 4 seeds each, run to minute 180. We predict three quantities that the inference does not use, each estimated from a sample’s 16 cells: (i) the cycle-end time, the median minute at which a non-collapsed cell’s surface area doubles; (ii) the probability that a cell collapses by minute 120; and (iii) the probability that a cell exhausts its charged lysine-tRNA by minute 120 without collapsing. For each quantity we give the 90% interval of its predictive distribution.

## 3 Results

### 3.1 SpeedyCell matches the reference

We simulate 200 cells (procids 1–200) to simulated minute 120 with both SpeedyCell and the reference code, and compare the 199 matched pairs that complete in both implementations.^1^ Across the full cycle, the distributions of the seven class totals overlap closely (Fig. 2).

**Figure 2:**
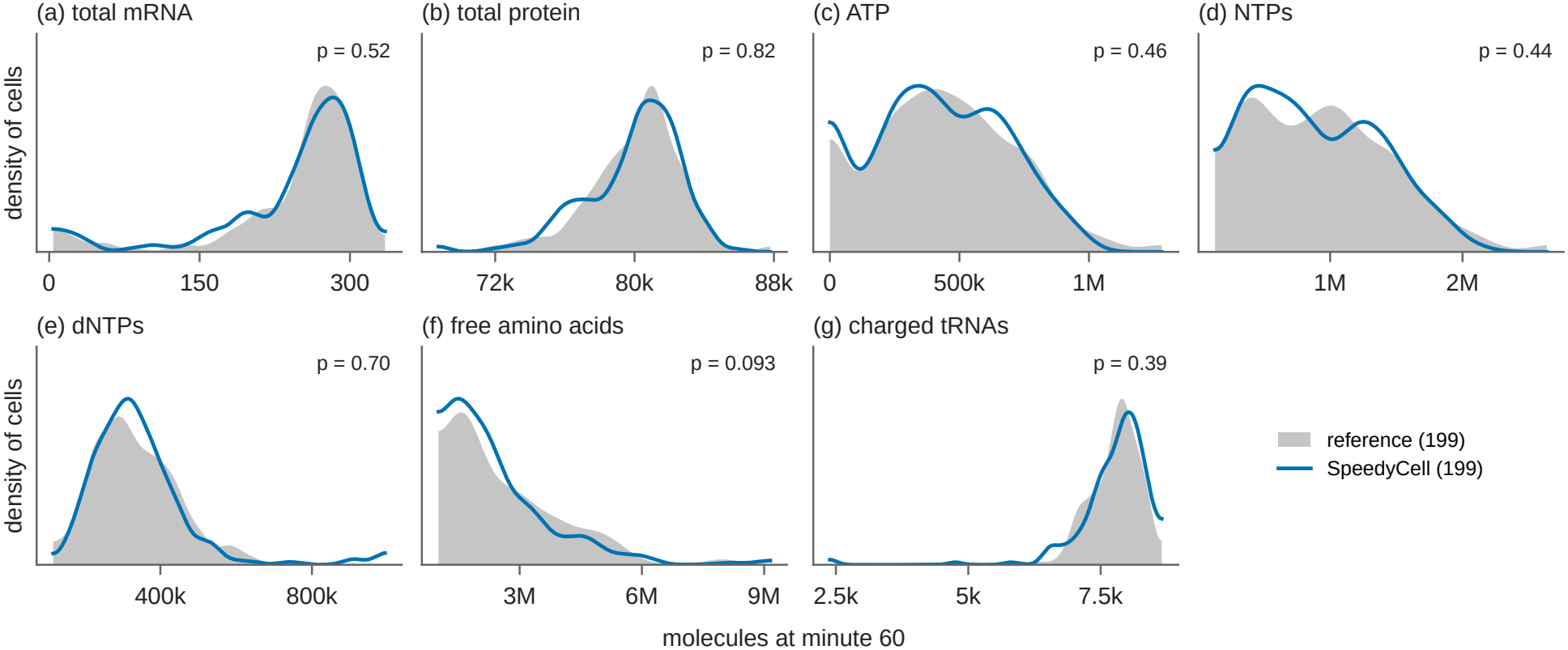
Distributions at minute 60 of the full cycle, 199 cells each: reference (grey) and SpeedyCell (blue). Each curve is a Gaussian kernel density and can end abruptly at the limits of the panel’s data. Heights are scaled separately in each panel. The panels are the seven class totals. Each panel gives the smaller of its KS and Welch *p*-values, before correction.

#### Distributions, events and pools

To test statistical equivalence quantitatively, we compare the two ensembles at seven snapshots spanning early, mid and late growth: simulated minutes 5, 10, 19, 30, 60, 90 and 120 (Fig. 3; minutes 5, 10 and 19 match the 20-minute reference control below, where minute 19 is the final recorded minute after the discarded first minute). At each snapshot, between 1,426 (minute 5) and 2,259 (minute 120) CME species and class totals have nonzero variance, giving 12,771 observable–minute pairs in total. Running both a two-sample KS test and a Welch *t*-test on each pair yields 25,542 observable tests, and adding 17 milestone tests across the six cycle events (6 KS, 6 Welch and 5 Fisher exact tests, as every cell initiates replication) gives 25,559 two-sample tests in all.

**Figure 3:**
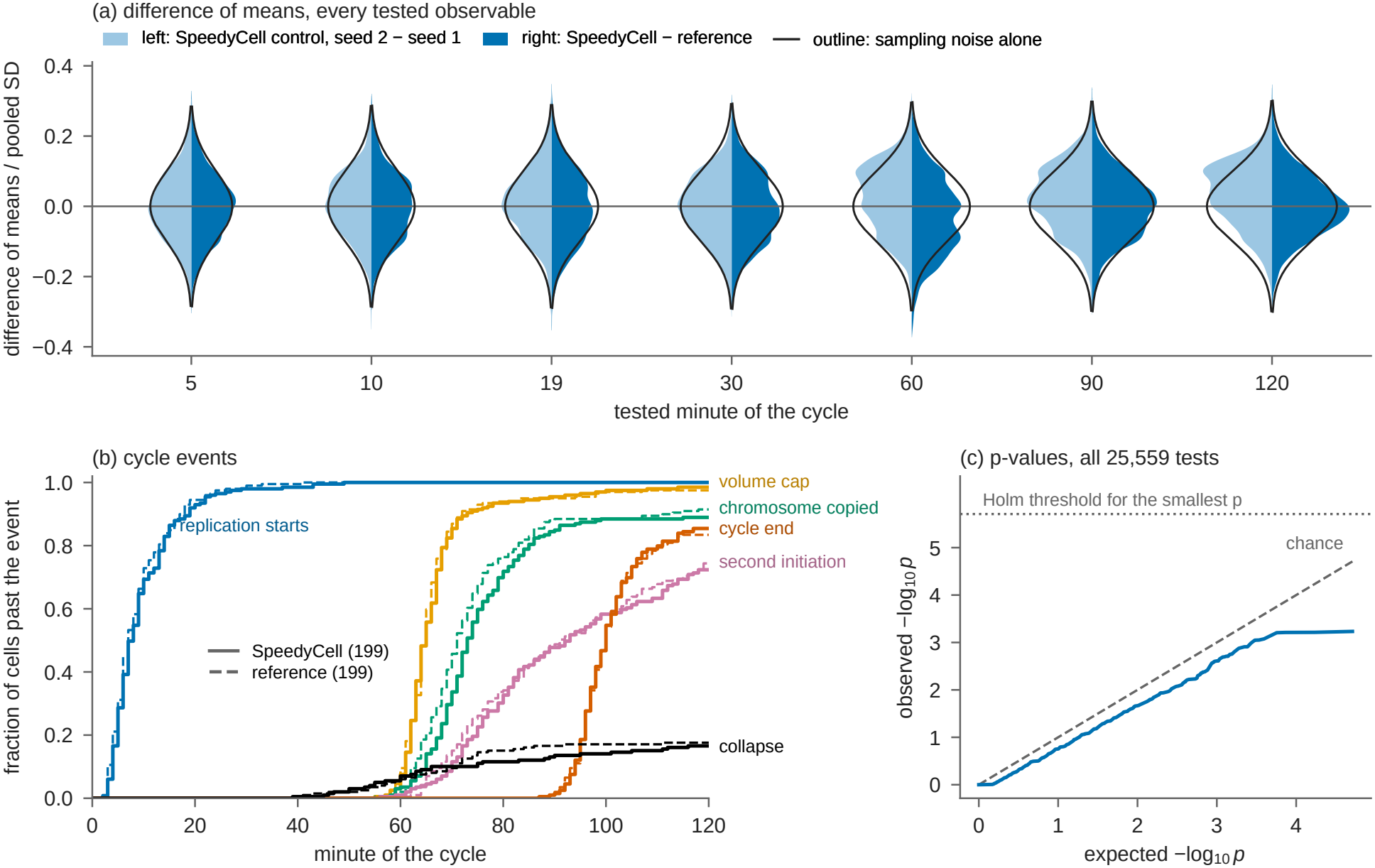
SpeedyCell against the reference over the full cycle, 199 cells each. **(a)** Standardised difference in ensemble-mean molecule counts across the 199 cells per ensemble for every tested observable (each active CME species or class total), 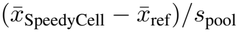 where *s*_pool_ is the pooled standard deviation, at the seven tested simulated minutes (5, 10, 19, 30, 60, 90 and 120, evenly spaced, not to scale). Each minute shows two half-violins (Gaussian kernel, SD 0.02): SpeedyCell minus reference (right, dark blue) and the SpeedyCell control, seed 2 minus seed 1 (200 cells each; left, light blue). Width is proportional to the number of active observables (1,426 at minute 5 to 2,259 at minute 120); black outlines show the normal curve expected from independent sampling noise. There is no cumulative drift between SpeedyCell and the reference: the right half dips transiently at minute 60 and returns to zero at minutes 90 and 120, whereas the same-code control shifts upward from minute 60 onward. Both shifts reflect correlated gene copy numbers during chromosome replication (minute 60 mean ± SE over procids: −0.13 ± 0.05 and +0.10 ± 0.05), shared via SpeedyCell’s seed-1 cells with opposite signs. **(b)** Fraction of cells past each milestone event, SpeedyCell (solid) and reference (dashed). By minute 120, 33 SpeedyCell cells and 35 reference cells collapse (Fisher’s exact test, *p* = 0.89). **(c)** Observed against expected −log_10_ *p* for all 25,559 tests. The dotted line is Holm’s threshold for the smallest *p*-value; every Holm-adjusted *p*-value equals 1.00.

No test detects a difference between SpeedyCell and the reference (Table 2). Every Holm-adjusted *p*-value equals 1.00 (the smallest raw *p*-value is 5.9 × 10^−4^, well above the Holm threshold 0.05*/*25,559 ≈ 2.0 × 10^−6^, and the smallest among the event tests is 0.062). For a single observable’s mean, the tests have 50% power to detect a shift of 0.48 pooled standard deviations after Holm correction; smaller differences can pass unseen. Collapse rates also agree: 35 of 199 cells collapse in the reference versus 33 in SpeedyCell (Fisher’s exact test, *p* = 0.89; power bounds in Appendix C). The targeted pool check on the six nucleotide pools passes across all seven snapshots, with a maximum deviation of 1.93 standard errors (Appendix C also verifies stricter single-ensemble definitions).

**Table 2:** Summary of the ensemble equivalence tests alongside two same-code null controls. Each row reports the number of matched cells per ensemble, the tested simulated-minute window, the total number of two-sample KS, Welch and Fisher tests, the smallest unadjusted and Holm-adjusted *p*-values, the percentage of raw *p*-values below 0.05, and the largest standardised deviation |*z*| (in standard errors, SE) across the six targeted nucleotide pools. SpeedyCell versus the reference is statistically indistinguishable from comparing either code against itself.

| Comparison | Cells<br>per side | Window<br>(min) | Tests | Min raw *p* | Min Holm *p* | Raw *p* < 0.05<br>(%) | Max pool \|*z*\|<br>(SE) |
|---|---|---|---|---|---|---|---|
| SpeedyCell vs. reference | 199 | 5–120 | 25,559 | 5.9 × 10<sup>−4</sup> | 1.00 | 2.6 | 1.93 |
| SpeedyCell control | 200 | 5–120 | 25,559 | 2.9 × 10<sup>−4</sup> | 1.00 | 2.2 | 2.07 |
| Reference control | 199 | 5–19 | 9,054 | 8.2 × 10<sup>−5</sup> | 0.74 | 1.8 | 2.01 |

#### Null controls and raw *p*-values

To calibrate what pure Monte Carlo sampling noise looks like under this testing battery, we run two same-code null controls in which both ensembles come from the same implementation and differ only in random seeds: a SpeedyCell control (seed 2 versus seed 1, 200 cells per side to minute 120; Fig. 3a) and a reference control (the reference runs above versus an independent 20-minute reference set, 199 cells per side to minute 19). As summarised in Table 2, SpeedyCell versus the reference behaves like the two null controls on every summary metric: its smallest raw *p*-value (5.9 × 10^−4^) is larger than in either control (2.9 × 10^−4^ and 8.2 × 10^−5^), its minimum Holm-adjusted *p*-value is 1.00, and its maximum pool deviation (1.93 standard errors) is smaller than in both controls (2.07 and 2.01).

Because Holm’s correction is conservative across thousands of correlated tests, we also compare the overall fraction of raw *p*-values below 0.05 (Table 2). All three fractions lie below the nominal 5% (2.6% for SpeedyCell versus reference, 2.2% for the SpeedyCell control and 1.8% for the reference control), likely because many species have small integer counts for which the KS test is conservative. The slight excess in SpeedyCell versus reference over the SpeedyCell control occurs mainly at minute 60 and comes from correlated gene copy numbers during chromosome replication (Fig. 3a; full breakdown in Appendix C). At minute 60, gene copy numbers are shifted by −0.13 ± 0.05 standard deviations relative to the reference, while the SpeedyCell control shows a nearly equal shift of opposite sign (+0.10 ± 0.05). Because both comparisons share SpeedyCell’s seed-1 ensemble with opposite signs, a chance fluctuation in those cells produces both shifts, and the SpeedyCell-minus-reference density returns to zero at minutes 90 and 120 (Fig. 3a); our tests cannot separate this from a small real difference.

### 3.2 Speed of one cell

On one core, the reference takes 98.2 s per simulated minute and SpeedyCell takes 0.425 s, a ratio of 231 ×. The reference’s production runs use two CPUs per cell.^2^ It then takes 91.0 s per simulated minute, a ratio of 214 ×. Both ratios come from the first 20 simulated minutes of the cycle. The repeat-to-repeat variation of SpeedyCell is at most 3.5%.

Over a full cycle, the original study reports about 4 h of compute per cell on its hardware [6]. On our cluster, the reference takes a median of 3.03 h per completed cell with two CPUs (199 cells). SpeedyCell takes a median of 63 s per completed cell, with one process per core in 16-worker jobs (9,998 cells). The full-cycle ratio is 174× (Fig. 4b). It is lower than the per-minute ratios because later minutes cost SpeedyCell more: the cell grows, and a full cycle has 1.6 times as many CME events per minute as the first 20 minutes. The reference’s time goes mostly to per-second overheads that do not grow with the cell. We did not time a full SpeedyCell cycle alone. The speed-up therefore lies between 174× and 231×, depending on the definition (Appendix C).

**Figure 4:**
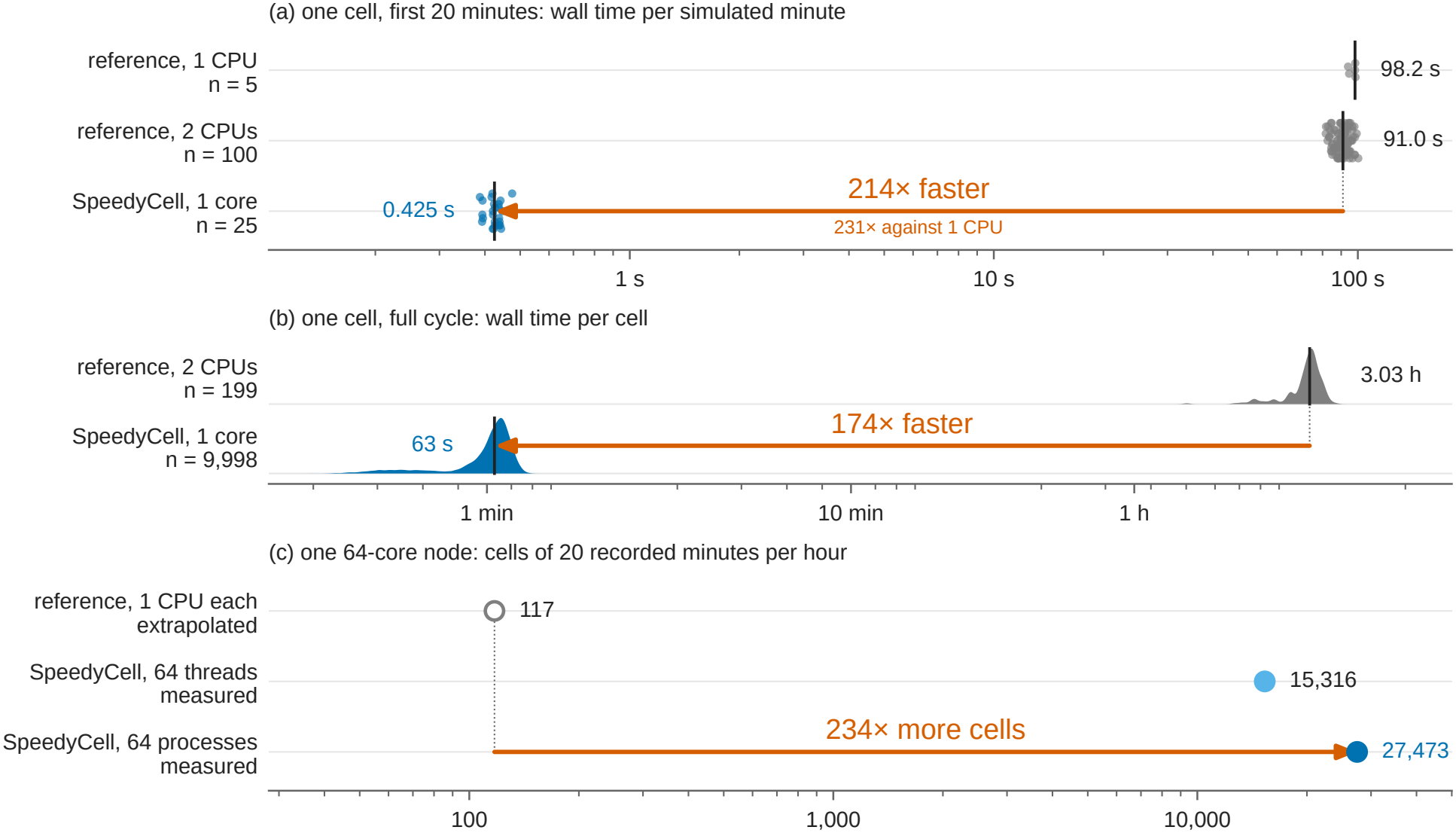
SpeedyCell’s speed-up is similar per simulated minute, over a full cycle and on a whole node. All panels have log axes with the same length per decade, so equal ratios are equal lengths. **(a)** Wall time per simulated minute of each timed run over the first 20 simulated minutes of the cycle; *n* is the number of runs. The reference runs with one CPU and with two; the two-CPU runs are 100 cells of the 20-minute reference set in Section 3.1. SpeedyCell runs 5 procids 5 times each. **(b)** Wall time per completed cell over the full cycle: Gaussian kernel densities of log_10_ time, with ticks at the medians. The reference has two CPUs per cell, as in its production runs; we ran it over the full cycle only in that setting, so (b) has one reference row against two in (a). SpeedyCell runs one process per core in 16-worker jobs, and was not timed alone. Cells that collapse finish sooner in both codes, which gives the low tails. **(c)** Cells of 20 recorded minutes per hour on one 64-core node. Open marker: extrapolated from the reference’s single-cell rate. Filled markers: SpeedyCell in one job, as 64 threads in one process or as one process per core; the arrow compares the latter.

Table 3 breaks down the wall time per simulated minute by computational component, and Fig. 4a shows the spread over cells:

- **The ODE solve** takes 58.3 s (59%). SpeedyCell solves the same equations in 0.20 s, at tighter tolerances. On the ODE step alone, SpeedyCell takes 2.96 ms per simulated second against `lsoda`’s 0.895 s. SpeedyCell changes four things: a compiled right-hand side, the FBDF solver, an automatic-differentiation Jacobian and a sparse linear solver. Appendix E investigates the effect of each change.
- **Rebuilds and input/output** take 35.7 s (36%): the ODE model is rebuilt every second and the CME every minute, with files written and read between them. SpeedyCell has none of these.
- **The CME event loop** takes 3.9 s (4%). SpeedyCell’s loop is 18× faster. Both loops are compiled, so the blocked search (Section 2.2) likely accounts for much of this gain, but we did not profile the reference’s loop to confirm it.

**Table 3:** Wall time per simulated minute on one core of an AMD EPYC 7543 processor, by component. The reference values are medians over 5 cells; in brackets, each component’s share of the reference’s total.

| Component | Reference (s) | SpeedyCell (s) |
|---|---|---|
| ODE solve | 58.3 (59%) | 0.20 |
| ODE rebuild (every second) | 15.7 (16%) | < 0.01 |
| CME rebuild (every minute) | 11.5 (12%) | < 0.01 |
| Input/output | 8.5 (9%) | 0 |
| CME event loop | 3.9 (4%) | 0.22 |
| Other | 0.3 (< 1%) | < 0.01 |
| Total | 98.2 | 0.425 |

Most of the reference’s cost comes from its implementation, not from the biology it represents. In SpeedyCell, the CME event loop is now the largest part, taking 51% of the time.

These numbers compare against the reference as its authors run it. The reference also has an optional compiled (Cython) right-hand side, which the authors’ scripts switch off. We did not time that option. The nearest equivalent we timed is lsoda on a compiled right-hand side (step 2 of Appendix E), which takes 14.71 ms per simulated second, against 2.98 ms for SpeedyCell’s step in the same timing job (2.96 ms in the separate timing above; the two agree within 1%). The Cython option would also leave the rebuilds and the file input/output in place. Even if it made the whole ODE solve free, the reference would still take 40 s per simulated minute, 94× slower than SpeedyCell.

### 3.3 Throughput on a node

Run as 64 threads in one process, SpeedyCell simulates 15,316 cells of 20 simulated minutes per node-hour. Each cell is then 2.05× slower than alone on one core. The cause is Julia’s stop-the-world garbage collector. Each cell allocates 0.63 GB, and at 64 threads the collector takes 44% of the wall time. With one single-threaded process per core, in the same job, the node simulates 27,473 cells per hour, 1.79× more (Appendix F). Each cell’s simulated trajectory is identical under either schedule, because each cell has its own random stream (Section 2.2).

For the reference, we assume 64 cells per node, one per core, each at its measured single-cell rate with no slowdown. That gives 117 cells per node-hour. This assumption favours the reference: its production runs use two CPUs per cell, and it was not measured on a full node. SpeedyCell gives 234× more (Fig. 4c).

### 3.4 What 10^4^ cells show

We run 1,000 procids with 10 seeds each, to minute 120. We measure four things:

- **Collapse**. The fraction of completed cells that collapse by minute 120, with a 95% Clopper–Pearson interval [33].
- **Event times**. Quantiles of each event time over all completed cells, with 95% intervals from a bootstrap that resamples procids [34]. A cell that does not reach an event by minute 120 counts as later than 120.
- **Variance from the initial state**. For each outcome, we split the variance between procids and within procids, with a one-way random-effects analysis of variance. Cells with one procid share their initial mRNA counts and differ only in their seed; if the initial state decided a cell’s fate, these siblings would behave alike. So the between-procid share is the part of the variance that the initial mRNA draws explain. The rest comes from the stochastic dynamics during the cycle.
- **Pool exhaustion**. We track 54 pools: nucleotides, deoxynucleotides, PEP, free and charged amino acids, and four totals. An exhaustion is a count of zero at a recorded minute. We count it only in non-collapsed cells, and divide by all completed cells. So each probability is the chance that a cell does not collapse and has the pool empty at some minute. We give 95% Clopper–Pearson intervals.

Additional details are given in Appendix C.

We observe that 9,998 of the 10,000 cells complete, meaning they run to minute 120; this includes most of the cells that collapse. The other 2 cells also collapse, but stop early because their ODE step then fails. The run takes 165 core-hours of cell compute, a median of 63 s per cell. This is more than the 51 s that the single-core rate over the first 20 minutes predicts (Section 3.2). Figure 5 shows the results.

**Figure 5:**
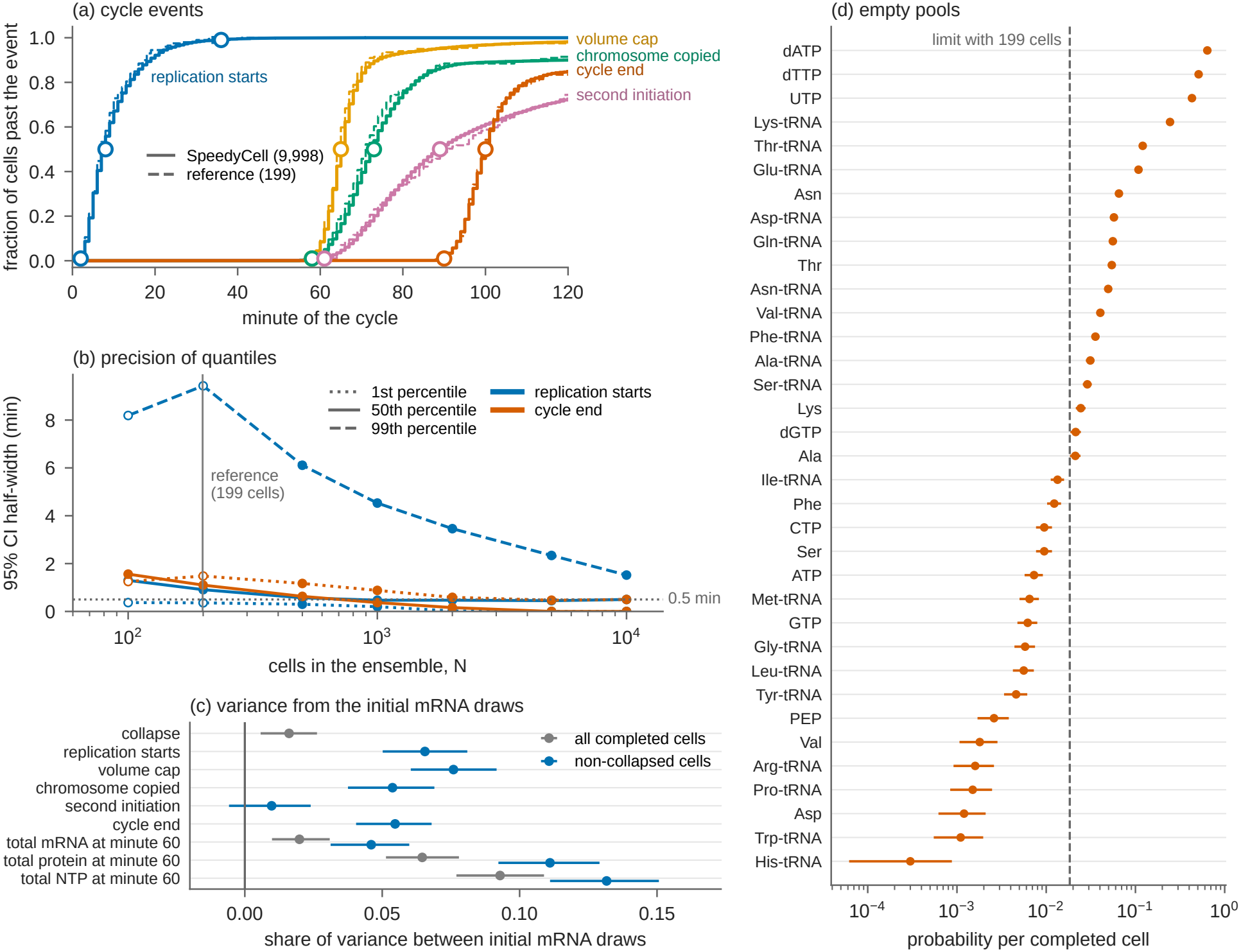
9,998 cells simulated with SpeedyCell over the full cycle. **(a)** Fraction of cells past each event; SpeedyCell (solid) and the 199 reference cells (dashed). Markers: SpeedyCell’s 1st, 50th and 99th percentiles, where they fall by minute 120. Fewer than 99% of cells reach each of the other events by then, so only the replication start has a 99th-percentile marker (Appendix C). The markers’ 95% bootstrap intervals are narrower than the markers, and many have zero width because event times are whole minutes. **(b)** Half-width of the 95% interval on three percentiles of two event times, against the number of cells. Open markers: fewer than 5 cells lie beyond the percentile, so the bootstrap is not valid. **(c)** The share of variance between procids, that is, from the initial mRNA draws, with 95% bootstrap intervals, over all completed cells (grey) or non-collapsed cells (blue). Collapse uses all completed cells only; event times use only the non-collapsed cells that reach the event. **(d)** Probability per completed cell of a pool that is empty at a recorded minute in a non-collapsed cell, with 95% Clopper–Pearson intervals. The dashed line is the upper limit of the 95% interval when 199 cells show no event; pools left of the line are too rare to measure with that many cells. tRNAs are the charged forms. The other 19 of the 54 pools are never empty at a recorded minute.

#### Collapse

16.3% of cells (1,628 of 9,998) collapse by minute 120 (95% interval 15.6–17.0%). 95% of these (1,544 cells) have PEP at zero at a recorded minute. Thornburg et al. [6] report that “roughly 16%” of their 207 cells ran out of PEP: 33 cells, 15.9% (95% interval 11.2–21.7%). Our estimate lies inside that interval. Our own interval is much narrower because the ensemble is larger, but their criterion may differ from ours.

#### Event times

The median cell starts replication at minute 8, reaches the volume cap at minute 65, copies its chromosome by minute 73 and ends its cycle at minute 100 (Fig. 5a). The original study reports means of 10, 64, 70 and 97 minutes for these events, with ranges of 3–36, 56–72, 56–90 and 88–112 minutes [6, their Fig. 3]. Our medians are close to these means. Our 199 reference cells are the direct test of SpeedyCell, and they agree with it (Section 3.1). 84.8% of cells reach the end of the cycle by minute 120, so the 99th percentile of the cycle time lies beyond minute 120. With 10^4^ cells, the 99th percentile of the replication start has a 95% interval of ±1.5 minutes (Fig. 5b). With 199 cells, fewer than 5 cells lie beyond that percentile, so a bootstrap cannot give a valid interval.

#### The initial state explains little

Separating the effect of the initial state from that of the dynamics needs many initial states and repeated cells from each. Our ensemble has both, with 10 seeds for each of 1,000 procids. An ensemble with one cell per procid, such as those in Section 3.1, cannot make this split at any size. The initial mRNA draws explain 1.6% of the variance in collapse (95% interval 0.6–2.6%; Fig. 5c). In non-collapsed cells, they explain at most 8% of the variance in any event time. For the mRNA, protein and nucleotide totals at minute 60, they explain at most 13%. So in this model, two cells with the same initial state are almost as different as two random cells. Whether a cell collapses is mostly decided by the stochastic dynamics during the cycle, not by its initial mRNA counts. The size of the ensemble makes the collapse share precise. Across random subsets of 100 cells from this run (10 procids with 10 seeds each), 95% of the estimates lie between −7% and 15% (the estimator can go negative, Appendix C), so one such ensemble could suggest either no effect or a sizeable one. The model varies no other part of the initial state, so this result does not cover variation in, for example, cell size or protein content.

#### Pools run dry

35 of the 54 tracked pools are empty at a recorded minute in at least one non-collapsed cell (Fig. 5d). Some events are common. dATP is empty at some minute in 63.9% of cells, dTTP in 51.0%, UTP in 43.0% and charged lysine-tRNA in 24.4%. Others are rare: GTP in 0.62%, ATP in 0.73% and PEP in 0.26%. These counts leave out collapsed cells, 95% of which have PEP at zero. The rarest event we see is an empty charged histidine-tRNA pool, in 3 cells (3 × 10^−4^). For an event that 199 cells never show, the upper limit of the 95% interval is 1.8%. The ensemble tests check these pools only through their count distributions at seven minutes. SpeedyCell’s deoxynucleotide total is within 1.60 standard errors of the reference’s at every tested minute of the cycle, above it up to minute 60 and below it after. A difference too small for the tests to detect could still shift the dATP and dTTP rates. Within a minute, pools can also empty between records. Charged isoleucine-tRNA, for example, is empty at some hook in 24.7% of cells but at a recorded minute in only 1.3%. Only SpeedyCell records each hook, so these within-minute numbers are not validated against the reference. In the reference’s model, translation does not consume charged tRNA directly, so an empty charged-tRNA pool delays only the recycling of tRNA, not protein synthesis.

### 3.5 An uncertainty workflow

We run the three steps of Section 2.5: a prior predictive ensemble, an SMC-ABC posterior, and a posterior predictive ensemble. Figure 6 shows the results and Table 4 their cost. All the runs are variants of the published model, with two parameters changed.

**Figure 6:**
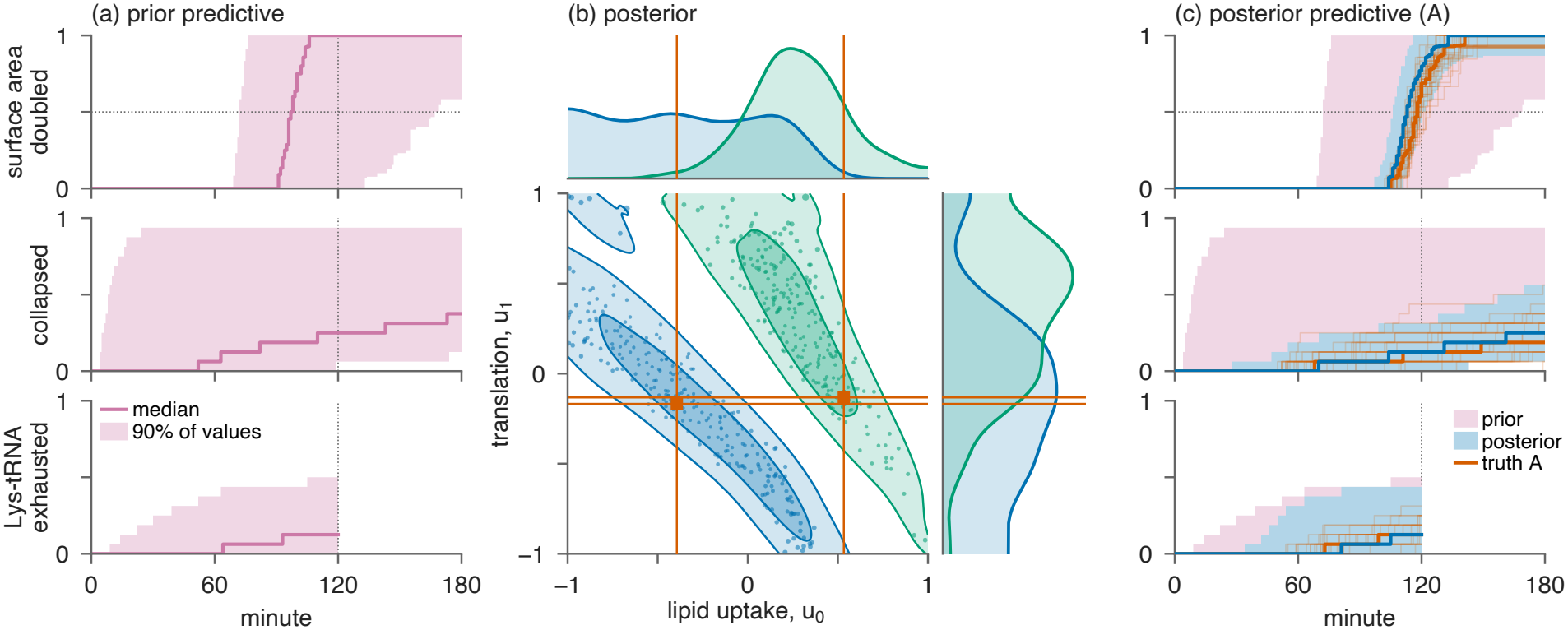
Two-parameter inference on synthetic data. The parameters are *u*_0_ and *u*_1_, the log_2_ multipliers of the five lipid-uptake constants and of the ribosome’s rate constant, and the prior is uniform on the square shown in (b). Every simulation, in ABC and in the predictive ensembles, is an ensemble of 16 cells. **(a)** Prior predictive. Each of 250 samples from the prior gives three curves: the fraction of its 16 cells that, by each minute, have doubled their surface area (top), have collapsed (middle) or have exhausted their charged lysine-tRNA (bottom). The surface-area fraction counts only cells that do not collapse by minute 120; the cycle-end time is the minute at which it crosses 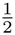 (horizontal dotted line). Exhaustion is recorded only to minute 120 (vertical dotted line). Lines are medians over samples, and bands span 90% of samples. **(b)** SMC-ABC posteriors for observations A (blue) and B (green), shown as the 250 weighted particles of the final generation, the 50% and 95% highest-density regions, and the marginal densities above and to the right. Orange lines mark the true injected values. Each injection lies inside its 95% region, at a credible level of 0.10 for A and 0.36 for B. Each posterior is a ridge (correlation −0.92 for A) along which faster lipid uptake trades against slower translation. **(c)** Posterior predictive for observation A. As (a), but for 250 samples resampled from the posterior (blue), plotted over the prior’s band (purple). Orange shows 32 ensembles run at truth A as thin lines, with their median in bold. Their spread is that of an ideal posterior. The posterior narrows the prior’s 90% interval by a factor of 6.79 for the cycle-end time, 2.80 for collapse and 1.14 for exhaustion.

**Table 4:** The cost of each workload. SpeedyCell: the measured core time of the cells. One node: the time on one 64-core node, extrapolated from the cells’ core time with the measured per-cell slowdown on a full node. Reference: extrapolated, at one CPU per cell and 98.2 s per simulated minute, every cell to the workload’s last minute (120 minutes, or 180 for the predictive ensembles), and 0.79 of that per minute for a cell that SpeedyCell stopped early (Appendix D); rounded to two significant figures. Ratio: reference over SpeedyCell. For the fidelity ensemble, the reference’s measured cost, with two CPUs per cell, is 1,176 core-hours.

| Workload | Cells | SpeedyCell<br>(core-h) | One node<br>(h) | Reference<br>(core-h, extrapolated) | Ratio |
|---|---|---|---|---|---|
| Fidelity ensemble (Section 3.1) | 199 | 3.2 | 0.08 | 630 | 198 |
| 10<sup>4</sup>-cell ensemble (Section 3.4) | 9,998 | 165 | 4.3 | 32,000 | 191 |
| Pilot | 5,632 | 67 | 1.8 | 17,000 | 255 |
| Prior predictive | 4,000 | 80 | 2.1 | 18,000 | 223 |
| Observations (four candidates) | 64 | 0.5 | 0.01 | 180 | 375 |
| ABC, observation A | 50,176 | 684 | 18.0 | 160,000 | 228 |
| ABC, observation A (repeat) | 51,200 | 701 | 18.4 | 160,000 | 227 |
| ABC, observation B | 51,200 | 665 | 17.5 | 160,000 | 235 |
| Posterior predictive | 4,000 | 91 | 2.4 | 18,000 | 202 |
| Truth’s ensemble | 608 | 14 | 0.37 | 2,800 | 201 |
| Demonstration, total | 166,880 | 2,304 | 60.6 | 530,000 | 229 |

#### The posteriors recover the truth

For both observations, the truth lies inside the 95% highest-density region of the posterior (Fig. 6b). Its credible level is 0.10 for observation A and 0.36 for B; a level above 0.95 would put it outside the region. Each posterior is a ridge along which faster lipid uptake trades against slower translation, with a correlation of −0.92 for A and −0.85 for B. The data constrain this combination better than either parameter alone, so each marginal narrows less than the joint posterior does. For observation A, the marginal standard deviation is 0.699 of the prior’s for lipid uptake and 0.78 for translation; for B, it is 0.45 and 0.69.

It is important to note that the posteriors are approximate. Each run reached its cap of 3,000 simulations before any generation accepted fewer than 5% of its proposals. Its posterior is generation 3, whose tolerance is 2.3 to 2.6 times the noise floor, so it is wider than the exact posterior for its observation. The ABC inference itself is also a stochastic process; to see how much its posterior varies from run to run, we repeated the run on observation A with different seeds (Appendix D). The two posteriors agree, with a classifier two-sample score [35] of 0.54, where 0.5 means that the classifier cannot tell them apart (Fig. D1).

#### The posterior narrows the predictions

Under the prior, the cycle-end time has a 90% predictive interval of 72 to 167 minutes (top panel of Fig. 6a). Under the posterior for observation A, this interval narrows 6.79×, to 106–120 minutes (top panel of Fig. 6c). The collapse probability narrows 2.80×, from 0.06–0.94 to 0.00–0.31 (middle panels of Fig. 6a and c). Both intervals are close to those of a perfect posterior, one concentrated at the truth. An ensemble of 32 samples, all at truth A, gives 112–122 minutes and 0.00–0.31 (orange in the top and middle panels of Fig. 6c). In contrast, the lysine-tRNA exhaustion probability narrows only 1.14×, from 0.00–0.50 to 0.00–0.44 (bottom panels of Fig. 6a and c).

Exhaustion narrows so little because most of its variance does not come from the parameters. We split the variance of each quantity into the parts that the parameters, the initial state (procids) and the stochastic dynamics (seeds) explain (Appendix D). Exhaustion depends mostly on the stochastic dynamics, which no parameter value removes: seeds explain 0.84 of its variance under the prior and 0.85 under the posterior. The cycle-end time is the opposite case. Under the prior, the parameters explain 0.90 of its variance; under the posterior they explain only 0.19, and the stochastic dynamics explain most of the rest. As in Section 3.4, the initial state explains little: procids explain at most 0.08 of the variance of any of the three quantities, under either distribution.

#### Each step costs hundreds of core-hours

Each ABC run costs 665 to 701 core-hours of cell compute (Table 4), about 18 h on one 64-core node. The predictive ensembles cost 80 and 91 core-hours. The whole demonstration, including the pilot, costs 2,304 core-hours. The same workloads with the reference would cost an estimated 5.3 × 10^5^ core-hours, 229 times as much, and 1.6 × 10^5^ for one posterior. This ratio is close to the per-minute speed-up of Section 3.2, because the estimate scales the reference’s single-cell rate.

## 4 Discussion

### The computational cost was in how the model runs

The syn3A equations cost 0.425 s per simulated minute in SpeedyCell. The reference spends 98.2 s, mostly in a Python right-hand side with a finite-difference Jacobian, and in rebuilds every simulated second. Compiling the right-hand side gives most of the ODE’s gain (Appendix E), so SpeedyCell’s speed does not rest on a new numerical method.

Our changes to the ODE solve may also apply to a newer model, though with much smaller relative impact. The 4D model of syn3A [7] is a separate, spatial model whose public code computes metabolism through the same odecell and lsoda path as the well-stirred reference. Replacing that metabolic ODE path with a compiled solver would eliminate only the few hours of CPU ODE time per cell cycle—on the order of a few percent of the 4 to 6 days (96– 144 h) per cell cycle on two GPUs. Moreover, although the spatial submodel solves a reaction–diffusion master equation (RDME), which is formally a high-dimensional CME, our 18 × CME speed-up does not carry over directly to it: Lattice Microbes simulates the spatial RDME on GPUs using a lattice-based multiparticle diffusion algorithm rather than the single-core CPU direct-method reaction scan accelerated by our blocked search. Substantially accelerating the 4D spatial model would therefore require optimising the GPU RDME solver itself rather than applying the CPU-side methods used here.

Other whole-cell models show that implementation matters. The *E. coli* model costs about 40× less per cell than the smaller *M. genitalium* model, whose metabolism is also modelled by flux balance analysis [3], after changes to its inner loops, solver and file input/output [5]. SpeedyCell keeps the kinetic ODE and the exact CME of the syn3A model, so its speed does not come from simplifying the model.

### Limitations

The reference does not seed its CME, so no trajectory can be compared exactly and our evidence for SpeedyCell’s fidelity is statistical. The ensemble tests compare marginal distributions, not correlations between observables, and they detect a shift of 0.48 standard deviations in one observable. A smaller systematic difference could pass. Candidates include the gene copy numbers at minute 60 (Section 3.1) and the deoxynucleotide total, which is 1.4–6.1% above the reference up to minute 60 and 3.0–3.7% below it after, but at most 1.60 standard errors from zero. The one numerical setting that differs is SpeedyCell’s tighter ODE tolerance (relative 10^−8^ against 10^−6^), and we did not rerun SpeedyCell at the reference’s tolerance. We test one version of one model, and the ensemble tests cover only the published parameter values. Away from them, our evidence is the check of the rates against the reference’s own code (Section 2.2); we did not compare ensembles of SpeedyCell and the reference at other values. SpeedyCell’s results are bit-identical only on the same CPU type. Finally, we can compare SpeedyCell with the reference only at recorded minutes, so our tests do not check behaviour within a minute, such as pools that empty and refill between records.

The inference demonstration has limits of its own. The data are synthetic, simulated by SpeedyCell at known parameter values, so it says nothing about how well the model fits real cells. It varies two parameters under a hypothetical prior. Its posteriors are approximate, as each run stopped at its simulation cap with a tolerance more than twice the noise floor. Its reference costs are extrapolated from the reference’s single-cell rate, not measured.

### What the speed-up makes possible

At about a minute of compute per full cycle, an ensemble of 10^4^ cells costs a few node-hours. This scale gives scientific insight that an ensemble of 199 cells cannot (Section 3.4). It fixes the collapse rate to within about a percentage point and reaches events as rare as 3 × 10^−4^ per cell. Repeating each initial state also separates the variance that the initial state explains from the variance that the dynamics produce, and shows that the initial mRNA counts explain little of it.

Weather and climate modelling show a similar pattern. One weather simulation gives one possible future, so forecasters run ensembles from slightly different starting states to estimate the probability of each outcome [36]. Beyond a forecast’s useful range, the runs spread as widely as the weather itself, and today’s weather says little about next month’s. Yet the climate still fixes the usual weather for that month, and climate scientists run large ensembles to separate this internal variability from the response to external forcing [37]. Our cells behave in a similar way (Section 3.4). Cells from one initial state spread almost as widely as the whole population, and the initial counts say little about which cell will collapse, but the ensemble still fixes the collapse rate. The cause of the spread differs. Weather forecasts diverge largely because small differences in their starting states grow, while cells of one procid start identical and diverge through their random reaction events.

The same cost matters for simulation-heavy inference: methods such as approximate Bayesian computation or neural posterior estimation call the forward model many times [9, 38]. Faster hybrid simulators have already made such inference practical for compartmental models [39]. Our inference demonstration shows the scale for a whole-cell model. One ABC posterior on two parameters took about 51,200 cells and 665–701 core-hours, or about 18 h on one node. With the reference, at one CPU per cell, the same posterior would take about 102 days on that node.

## Code and data availability

SpeedyCell is available as a Julia package at https://github.com/MACSYS-CoE/SpeedyCell.jl [11]. The results in this paper use version 0.2.0 (git commit `164b976`), whose committed `Manifest.toml` pins every dependency. The reference model is `Minimal_Cell` at commit db048ac [15].

## Declaration on AI usage

Following the disclosure principles of the Leiden Declaration on Artificial Intelligence and Mathematics [40], we record the AI tools this work relied on. A large language model (Claude Opus 5.5) was used for most of the coding, including writing, refactoring and debugging the simulation and analysis code, under instruction from the authors. Every number from our runs and every figure comes from a script in the repository, and the authors take full responsibility for the content of this paper.

## Appendix A Reference behaviour that SpeedyCell reproduces

### Changes to the reference harness

We run the authors’ scripts with small changes. None is intended to change the equations, solvers, tolerances, seeds or coupling. The main ones are these. (1) Empty stand-ins replace three Python modules that the scripts import but do not use. (2) A counter replaces a table parser’s random table names, because repeated names crashed runs at random. (3) Each cell runs as its own job instead of a Message Passing Interface (MPI) rank; the ranks never communicate. (4) Timers wrap the main library calls. (5) Linear-algebra libraries use one thread. (6) Three Python packages are pinned to versions that parse the model files.

#### Behaviour reproduced deliberately

Our results describe the model with the following choices; we did not test how the biological results depend on them. SpeedyCell reproduces them, because they change the trajectories:

- **The first minute is discarded**. The reference’s first restart reloads the state at *t* = 0, not at *t* = 60 s. So recorded minute *k* is *k* minutes of dynamics with the per-minute rate rules, from the initial counts.
- **Hook timing**. The hook runs at the first CME event at or after each whole second of the minute. If this hook’s event is at *t*_*h*_ and the previous hook’s at *t*_*h*−1_ (with *t*_0_ = 0 at the start of the minute), the ODE integrates the span ⌈max(round(*t*_*h*_ − *t*_*h*−1_, 2), 0.1)*/*0.1⌉ × 0.1 s: the reference’s 0.1 s output steps run until they reach the rounded gap. A gap of 1.004 s thus gives 1.0 s, and 1.006 s gives 1.1 s. The span does not change the CME clock. A second with no CME event has no hook.
- **Write-back**. ODE concentrations become counts with round-half-to-even. The nucleotides that the CME has used are subtracted from their pools (Section 2.1) in a fixed order, capped at the pool, and the unpaid remainder carries over.
- **Cell size**. The surface area is recomputed from the lipids and 93 membrane proteins at every hook. Transcription and replication use a rounded integer volume; translation and the ODE use the unrounded one.
- **Transcription costs** use base counts that are permuted in the reference code. We keep the permutation, because SpeedyCell reproduces the model as published.

##### One divergence

When a cell’s metabolism has stopped (ATP at zero), a small negative ODE value can round to a count of −1. The reference writes counts as unsigned integers, so −1 becomes 2^32^ −1 in its internal state. SpeedyCell keeps the signed count and records it. This happens in 25 of the 9,998 completed SpeedyCell cells, all of which collapse by minute 120. In 3 of them, the first negative count comes a few minutes before the first short minute. No count is negative at any tested minute in either ensemble, so the divergence does not enter the ensemble tests. In the full-cycle pilot, every negative count was in a species that no CME reaction consumes (diphosphates and monophosphates such as GDP, CDP and AMP), and came after ATP reached zero, so no propensity used it. The main run does not record which species go negative.

## Appendix B The traced export

The reference’s model builders are not branch-free. Clamps, such as the guards on empty pools (max(1, pool)), are calls to min and max, and the tracer exports them as min and max operations. The cap on cell volume is a branch, which the tracer exports as an explicit choice between the capped and uncapped values. Any other comparison or truth test on a traced value is recorded, and the export stops if one occurs. The one exception is a check in pyLM, the Python interface of Lattice Microbes, that logs a non-positive rate and adds the reaction anyway, so it cannot change what is built.

A tracer can also lose a dependence silently: for example, when a plain float is added to a traced integer, or when a traced value is converted to a plain number or used as an index. None of these occurs in the reference code we export. As a backstop, a test rebuilds the reference model untraced at three states, with every count changed at random, and compares it with the export: the ODE right-hand side and initial values, the per-minute rate constants and the CME network. One state doubles the surface area, which passes the volume cap, and another sets a tenth of the counts to zero, which reaches the empty-pool guards.

## Appendix C Statistical details

### Speed-up range

We quote three ratios. Per simulated minute over the first 20 minutes, from one timing session, SpeedyCell is 231× faster than the reference on one CPU and 214× faster than the reference with two CPUs. Over a full cycle, from the median wall time per completed cell, it is 174×. That ratio uses the reference’s fidelity runs (two CPUs per cell) and SpeedyCell’s 10^4^-cell run (one process per core in 16-worker jobs). Other definitions give values inside or above this range. Without the reference’s startup, the per-minute ratio is 226×. Per cell of 20 recorded minutes it is 243×, because the reference simulates one extra minute.

#### Pool check

The pool check divides the difference of the two means by the standard error of that difference, which includes the sampling noise of both ensembles. It runs at every tested minute, 42 comparisons in all. Dividing by one ensemble’s standard error alone ignores the other’s noise, and is stricter. The largest deviation is 1.93 standard errors with our definition, 2.76 with the reference’s standard error alone and 2.70 with SpeedyCell’s, all for CTP at minute 19, so the check also passes under the stricter definitions.

#### Additional fidelity details

For the collapse-rate comparison (35 vs. 33 of 199 cells; Fisher’s exact test, *p* = 0.89), an uncorrected two-sided Fisher test at the 5% level has 80% power only for a rise in the collapse rate of about 1.7× or a fall to about 0.44×. Across all 25,559 SpeedyCell–reference tests, the smallest raw *p*-value (5.9 × 10^−4^) occurs for mRNA 0819 at minute 19, a rare mRNA with a mean of 0.13 molecules per cell in the reference and 0.29 in SpeedyCell; both same-code controls produce smaller raw *p*-values (2.9 × 10^−4^ and 8.2 × 10^−5^). For the fraction of raw *p*-values below 0.05 (2.6% vs. 2.2% in the SpeedyCell control), the largest gap occurs at minute 60 (4.3% against 2.4%) and is driven primarily by correlated gene copy numbers: excluding gene copy numbers reduces the fractions to 2.8% versus 2.2% at minute 60, and to 2.6% versus 2.4% across all tests.

#### Detectable shift

With *M* tests in all, *n*_*r*_ reference cells and *n*_*p*_ SpeedyCell cells, the detectable shift is

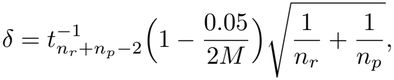

where 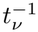 is the quantile function of Student’s *t* distribution with *ν* degrees of freedom, which equals the Welch degrees of freedom when the two variances are equal. *M* counts the KS and Welch tests together. A single shifted observable has the smallest *p*-value, so it must pass Holm’s first threshold, 0.05*/M*, two-sided. At a shift of *δ* its Welch statistic is centred on the critical value, so it rejects about half the time.

#### The 10^4^-cell analyses

Event-time quantiles use all completed cells, and a cell that does not reach an event counts as later than minute 120. The simulations stop at minute 120, so some non-collapsed cells have not yet reached the late events: 81.5% have reached the second initiation and 99.6% the end of the cycle. The variance split for event times leaves out the cells that have not reached the event. This could bias the split if the initial mRNA draws decided which cells are left out, but they explain only 1.6% of the variance in whether a cell reaches the second initiation by minute 120 (95% interval 0.4–2.7%). The variance split uses the method-of-moments estimator for unbalanced groups. It can give a negative share, and we report such values as they are. Event times are whole minutes, so the interval on a median narrows to one minute at a few thousand cells.

## Appendix D Details of the inference demonstration

### Summary statistics

Both statistics use the set ℐ of a simulation’s cells that neither collapse nor end in a failed ODE step, with *n* = |ℐ|. For a cell *i* ∈ ℐ, let *A*_*i*_(*t*) be its surface area at minute *t*, and *τ*_*i*_ the first minute at which *A*_*i*_(*τ*_*i*_) ≥ 2*A*_*i*_(0), or its last recorded minute if its surface area never doubles. Its growth rate *k*_*i*_ is the least-squares slope of ln *A*_*i*_(*t*) against *t* over the minutes *t* = 0, 1, …, *τ*_*i*_. The first statistic is the logarithm of the doubling time at the mean growth rate,

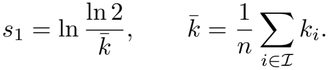

For the second, let *o*_*i*_(*t*) and *r*_*i*_(*t*) be cell *i*’s mean copy numbers over the 10 genes whose midpoints lie within 5 kb of the origin of replication, and over the 10 within 5 kb of the terminus. Each is averaged over the cell-cycle age *a* of an exponentially growing population,

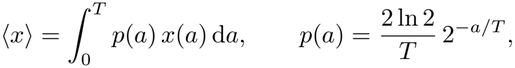

with *T* = 105 min [13] and *x*(*a*) interpolated linearly between recorded minutes. The statistic pools the cells:

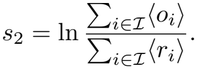

The distance between a simulation’s statistics **s** = (*s*_1_, *s*_2_) and the observation’s **s**^obs^ is

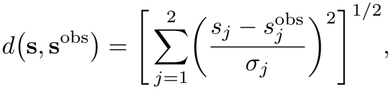

where *σ*_*j*_ is the standard deviation of *s*_*j*_ over 32 simulations (i.e. 32 independent 16-cell ensembles) at the published values: *σ*_1_ = 0.016 and *σ*_2_ = 0.032. The median distance over all pairs of these ensembles, 1.61, is the noise floor. A simulation with *n* = 0, or with 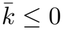, has an undefined statistic and *d* = ∞. Such simulations count towards a run’s cap, and only the first generation accepts them.

#### The pilot

The pilot chose the two parameters before any ABC run, with *K* = 16 cells per simulation, in three stages. (i) 32 simulations at the published values measure the noise of the two statistics; they also give the *σ*_*j*_ above. (ii) Each of the four candidate sets is varied alone, with 4 simulations at each of *u* = ±0.5 and ±1. A least-squares fit of the statistics against *u* gives their slope *b*. With the covariance ∑ of the statistics from (i), this gives a linearised posterior standard deviation, (*b*^⊤^∑^−1^*b* + 3)^−1*/*2^, where 3 is the precision of the uniform prior on [−1, 1]. Divided by the prior’s standard deviation, 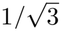, it is 0.093 for translation, 0.097 for lipid uptake, 0.11 for nucleoside transport and 0.69 for DNA replication. A smaller ratio means that the statistics constrain the set more, and we kept the two smallest. (iii) 256 draws from the joint prior on the chosen pair test the pair together, by leave-one-out rejection ABC: each draw in turn is the observation, the nearest 10% of the other draws are kept, and the standard deviation of the kept values is divided by the prior’s. The median ratio is 0.48 for lipid uptake and 0.58 for translation, below the 0.7 that we required before running SMC-ABC. These ratios are larger than in (ii), because the two parameters trade off against each other (Section 3.5) and because rejection with a finite tolerance widens the posterior. No pilot cell enters any other result.

#### SMC settings

Each generation’s tolerance is the median distance of the previous one, and new values are proposed with a Gaussian kernel of twice the population’s weighted covariance [32]. The SMC-ABC loop runs in Python. It passes each batch of 64 proposals, or 1,024 cells, to SpeedyCell in a new Julia process on 16 cores. Everything outside the cells’ own core time adds about 4% to the billed core time of each ABC run (Table 4): the Python loop, starting the Julia processes, reading and writing files, and cores that sit idle at the end of a batch.

#### The repeat run

The repeat run on observation A differs from the first only in its seeds. Its SMC seed sets its proposals and resampling, and its cells take procids and seeds that no other run uses, so the same parameter value gives a different simulation in the repeat than in the first run. We compare the two posteriors with a classifier two-sample score [35], which is 0.5 when the classifier cannot tell them apart (Fig. D1). In the repeat, the truth’s credible level is 0.44, and the marginal standard deviations are 0.670 of the prior’s for lipid uptake and 0.76 for translation.

#### Credible levels and the two-sample score

The posterior density is a weighted Gaussian kernel density estimate of the final particles. The truth’s credible level is the share of 20,000 draws from that estimate whose density is above the truth’s; the truth lies inside the 95% highest-density region if it is at most 0.95. For the two-sample score, each population gives 2,000 draws, and the score is the five-fold cross-validated accuracy of a 51-nearest-neighbour classifier on standardised coordinates. On Gaussians shaped like the pilot’s posteriors, it scores 0.54 for two samples of one distribution and 0.60 when one is shifted by a quarter of a standard deviation.

#### Predicted quantities

A cell exhausts its charged lysine-tRNA if the pool runs out at some hook in the first 120 minutes. A cell’s cycle-end time is the first recorded minute at which its surface area has doubled, and is later than minute 180 if it never doubles in its record. A sample’s cycle-end time is the median over its non-collapsed cells, taken as the ⌈*n/*2⌉-th smallest; no sample’s median falls beyond minute 180. A sample whose cells all collapse has no cycle-end time. The 90% intervals are the ⌈0.05*m*⌉-th and ⌈0.95*m*⌉-th smallest of the *m* values. The nested design splits the variance of each quantity’s per-cell value into three levels: between samples (the parameters), between procids within a sample (the initial state), and between seeds within a procid (the stochastic dynamics). The split uses the method-of-moments estimator for unbalanced nested designs [41], which can give a negative share; we report such values as they are. Its 95% intervals come from 1,000 bootstrap replicates, each of which resamples the samples, keeping all the cells of each. No cell failed to return in any production run.

**Figure D1:**
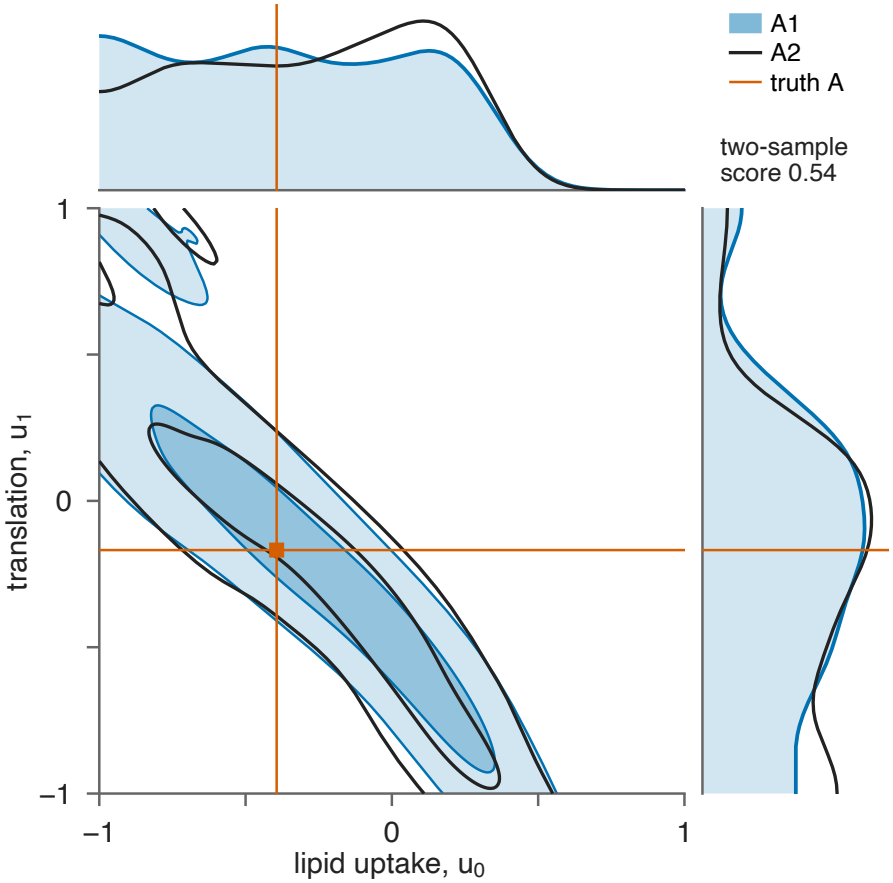
The two SMC-ABC runs on observation A agree. Runs A1 (blue, as in Fig. 6b) and A2 (black), which differ only in their seeds: marginal densities above (*u*_0_) and to the right (*u*_1_), and the 50% and 95% highest-density regions. Orange lines mark truth A (credible levels 0.10 and 0.44). The two-sample score is 0.54; it is 0.54 for two samples of one distribution and 0.60 when one is shifted by a quarter of a standard deviation.

#### EARLY stopping

SpeedyCell stops each cell of the demonstration when it collapses (Section 2.3); its record up to that minute is unchanged. Collapse is common under the prior, where 34% of the pilot’s cells collapse. At the published values, stopping collapsed cells saves 1.6% of the compute.

#### The reference’s cost

The extrapolated cost charges every cell the reference’s one-CPU rate of 98.2 s per simulated minute, measured over the first 20 minutes (Section 3.2), to the workload’s last minute. A cell that SpeedyCell stopped early is charged 0.79 of that: the reference’s median wall time for a collapsed cell over that for a non-collapsed one, in its full-cycle runs. That ratio comes from cells that collapsed before minute 120, so in the predictive ensembles, which run to minute 180, a cell that collapses later is charged too little, which lowers the ratio. The one-node times assume 64 cells at a time, each slowed by the measured per-cell slowdown on a full node.

## Appendix E The ODE speed-up, one change at a time

SpeedyCell changes four things in the ODE solve (Section 3.2): a compiled right-hand side, the FBDF solver, an automatic-differentiation Jacobian and a sparse linear solver. To separate them, we time the 1 s ODE step on its own at the 20 hooks of the unit checks, changing one thing at a time. All the steps run in one job on one AMD EPYC 7543 core. Each time is a median over 7 repetitions (14 for the reference, taken before and after the others), with a coefficient of variation of at most 1.7%.

1. **Tolerance**. Running the reference at SpeedyCell’s relative tolerance of 10^−8^ gives 0.74×, a slowdown. At its own tolerance of 10^−6^, the reference’s step fails the unit check against lsoda at 10^−8^ (relative error 3.5 × 10^−6^, above the check’s bound of 10^−6^). Every other step passes it. The largest relative error is 8.1 × 10^−8^, for step 2; SpeedyCell’s own step (step 5) gives 6.1 × 10^−8^, the value of the unit check in Section 2.2.
2. **A compiled right-hand side** gives 81×. This step also swaps SciPy’s lsoda for liblsoda, a C version of the same method, with the same 0.1 s output steps. In a separate profiling run of the reference, lsoda called the Python right-hand side about 2,400 times per simulated second, mostly for the finite-difference Jacobian, so the cost of each call dominated.
3. **FBDF in place of** lsoda gives 1.8×.
4. **An automatic-differentiation Jacobian** in place of finite differences gives 0.97×, no gain. FBDF forms one Jacobian per 1 s step, but factorises the matrix that contains it many times, so the way the Jacobian is computed matters little.
5. **A sparse linear solve** (KLU) in place of dense LU gives 2.9×.

From the reference as run to SpeedyCell, the factor is 296×, close to the 303× ratio of the ODE-step times in Section 3.2. Each factor depends on the changes before it, so another order would split the total differently. Even so, compiling the right-hand side gives most of the gain, and the three changes after it give 4.9× together. The ODE speed-up therefore comes mostly from compilation.

## Appendix F Throughput on a node

With threads in one process, the per-cell slowdown grows with the number of threads, to 2.05× at 64 (Fig. F1). Pinning threads, separate copies of the model per memory domain and more collector threads change little. Turning the collector off removes most of the slowdown, which identifies it as the cause. Almost all the allocation is in the ODE step at each hook: 44% in building the ODE problem (its parameters, initial state and a copy of the Jacobian’s sparsity pattern) and 48% in the solve, which sets up a new integrator and its caches. The CME allocates nothing. Reusing one integrator per cell would avoid most of this; we did not try, so that SpeedyCell stays the code we tested. One process per core gives a slowdown of 1.08×.

**Figure F1:**
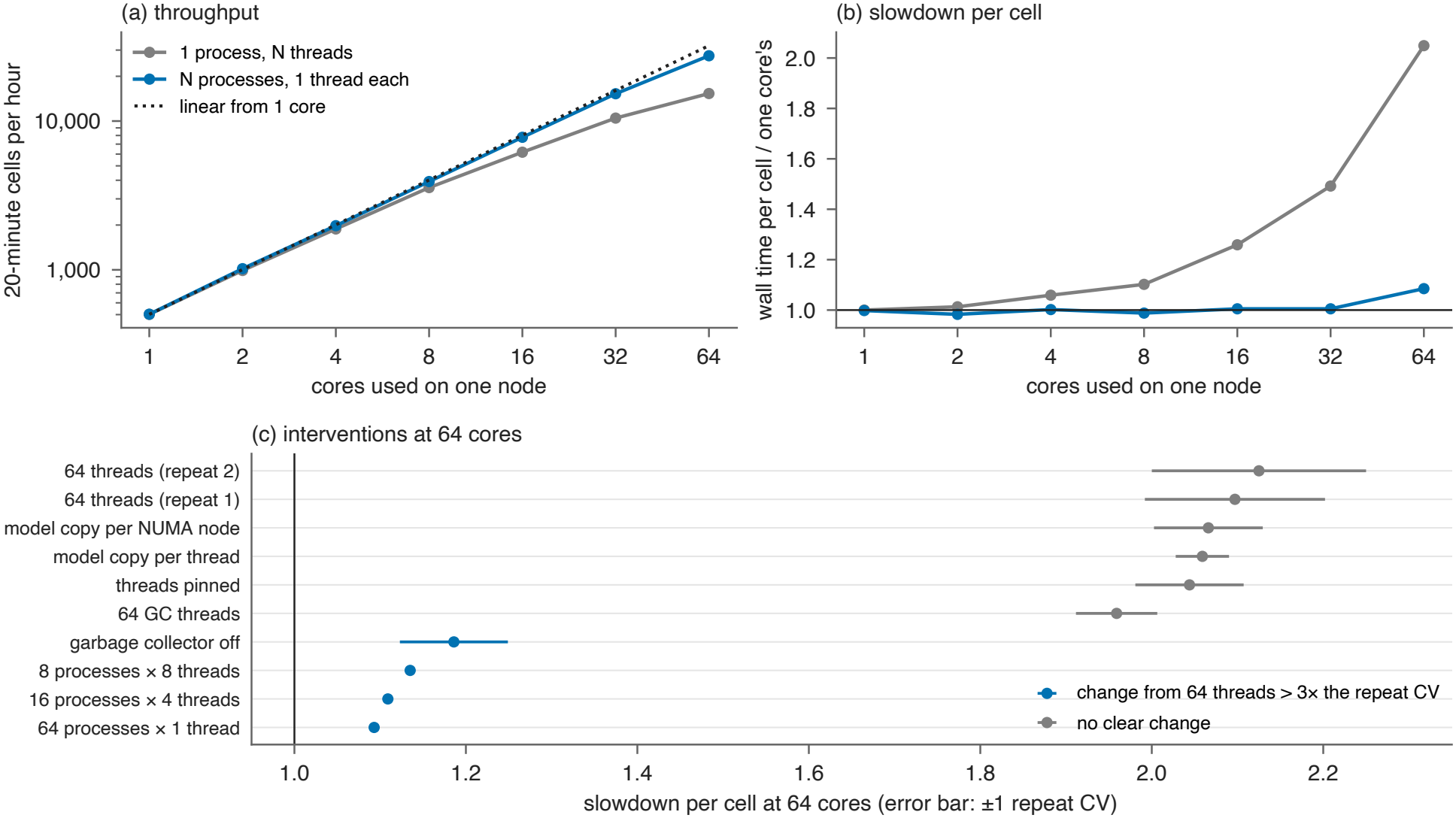
Throughput of SpeedyCell on one 64-core node. **(a)** Cells per hour against cores used, for threads in one process and for one process per core. The dotted line is linear scaling from one core. **(b)** The slowdown of each cell against one cell alone. **(c)** The slowdown at 64 cores under each intervention we tried, with ± 1 repeat coefficient of variation as error bars. Blue: the change from 64 threads is more than 3 times the repeat coefficient of variation. Grey: no clear change, within 3 times the repeat coefficient of variation. Turning the garbage collector off, or using several processes, removes most of the slowdown.

## Footnotes

1 One reference cell (procid 29) crashed at minute 119 after its ODE step drove ATP negative. We exclude that procid from both ensembles rather than substituting a replacement cell, keeping the ensembles matched on initial mRNA draws and avoiding selection bias. Because this removes a dying cell from the reference side only, keeping it would add one collapsed cell to the reference.

2 The second CPU does not double the speed because the simulation itself runs on one CPU. The second runs only the output thread of Lattice Microbes (Section 2.1).

